# Optimized method for deriving regionally discrete neuromesodermal progenitors with trilineage potential from human pluripotent stem cells

**DOI:** 10.64898/2026.12.09.772575

**Authors:** Emily L Pallack, Zhixin Liao, Brandon Hernandez-Pacheco, Nicole A Teaney, Niyera Mitchell, Rola A Kazaer, Sydney Guan, Nisha R Iyer

**Affiliations:** Tufts University, Department of Biomedical Engineering, Medford, MA, USA; Tufts University School of Medicine, Department of Neuroscience, Boston, MA, USA

## Abstract

Neuromesodermal progenitors (NMPs) are axial stem cells with encoded positional identity that give rise to the spinal cord, paraxial mesoderm, and neural crest. Although NMPs generate these lineages along the entire cervical-to-sacral axis, available human pluripotent stem cell (hPSC) protocols predominantly yield trunk NMPs; further caudalization tends to abolish key marker co-expression and multilineage potential. Here we describe a chemically defined protocol that generates NMP-like populations with discrete HOX profiles corresponding to cervical, thoracic, and lumbar segments. Initiating induction with FGF8 and CHIR before switching to FGF2 achieves higher induction efficiency than FGF2 alone while limiting the cost of FGF8. Adding additional factors during passaging maintains SOX2+/TBXT+/CDX2+ co-expression. Transcriptomic analyses confirm time-dependent acquisition of caudal HOX genes between days 3 and 9, and NMPs can be shifted to lineage-specifying media at any point to direct neuroepithelial, presomitic mesodermal, or neural crest fates with distinct HOX profiles. Our method is a meaningful advance toward scalable production of region-specific NMP derivatives for *in vitro* models and cell therapies spanning high-fidelity spinal circuits, musculature, and neural crest lineages.

**HIGHLIGHTS:**

- High-efficiency protocol yields SOX2+/TBXT+/CDX2+ NMPs with cervical–lumbar HOX identity
- FGF8 induction with FGF2 maintenance cuts cost and improves efficiency over current FGF2 methods
- Region-specific NMP populations have trilineage potential (neural, mesodermal, and neural crest fates)

**eTOC BLURB:** In this article, Iyer and colleagues have developed a modular protocol to generate region-specific progenitors (neuromesodermal progenitors) that retain the ability to differentiate to spinal cord, peripheral nervous system, and muscle progenitors. This system provides a platform for scalable production of diverse region-specific cell types.

## INTRODUCTION

Neuromesodermal progenitors (NMPs) are the linchpin of axial regionalization, enabling the coordinated development of regionally matched tissues and neural circuits along the body axis. The common developmental source for the spinal cord, peripheral nervous system (PNS), and portions of the musculoskeletal system^1–3^, NMPs are characterized by co-expression of the neural marker SOX2, mesodermal marker Brachyury (TBXT), and the HOX regulator CDX2^4–9^. As the primitive streak regresses and the embryo elongates, NMPs in the caudal lateral epiblast self-renew while colinear HOX activation establishes positional identity along the rostrocaudal (RC) axis. Concurrently, NMPs give rise to progenitors of the neural tube, presomitic mesoderm (PSM), and trunk and sacral neural crest^5,10^. The HOX code present at the time of NMP exit is inherited by these daughter populations, establishing the RC identity of each lineage^9,11,12^. Producing NMP-like cells from human pluripotent stem cells (hPSCs) in vitro thus offers a platform for generating diverse cell lineages that share a defined position along the body axis. This is important for investigating conditions characterized by regionally restricted onset or pathology across neural, neural crest-derived, and mesodermal lineages, including spinal cord injury^13,14^, spinal muscular atrophy^15^, amyotrophic lateral sclerosis (ALS)^16^, and Hirschsprung’s disease^17,18^.

Available NMP differentiation protocols leverage the balance and timing of signaling pathways that regulate regionalization and subsequent fate specification, including fibroblast growth factor (FGF), Wnt, retinoic acid (RA), and transforming growth factor beta (TGFβ) signaling. NMP-like cells were first derived from both mouse and human pluripotent stem cells by timed activation of Wnt and FGF signaling^4^. Exposure to FGF2 or FGF8 combined with Wnt activation via CHIR99021 (CHIR) is sufficient to induce HOX8-9⁺ thoracic identity, whereas addition of growth differentiation factor 11 (GDF11) is required for caudalization to HOX10⁺/HOX11⁺ lumbosacral identity^4,6^. The timing and concentration of FGF and Wnt exposure critically shapes the resulting HOX code^19^. Addition of RA drives spinal lineages, and sonic hedgehog (SHH) or bone morphogenetic protein (BMP) signaling further specifies ventral or dorsal spinal cord, respectively^20^. Trunk PSM is specified by Wnt together with higher FGF2 than used for NMP maintenance^21^, and neural crest by BMP and Wnt signaling^10,22,17^. Positional identity established in NMP-like cells is also retained in their derivatives in vitro, in both spinal neuroectoderm and trunk neural crest^20,23^.

Current protocols for deriving NMP-like cells achieve at most two of three key features: maintenance of a SOX2+/TBXT+ state, trilineage accessibility, and tunable axial identity. Gouti et al. first established SOX2+/TBXT+ co-expressing trunk NMPs within three days of FGF2 and CHIR treatment, with potential to form both SOX2+ neural tube and TBX6+ PSM^4^. Sun et al.^24^ and Kelle et al.^25^ demonstrated self-renewal of these NMPs across multiple passages, but their methods restrict downstream lineages to a generic HOX9+ trunk identity without further RC tunability. Lippmann et al.^26^ and Iyer et al.^20^ instead differentiate NMPs with FGF8 and CHIR over 5–10 days, achieving collinear activation of HOX1–HOX11 paralogs such that culture duration sets positional identity; the resulting spinal progenitors can be patterned dorsoventrally, but neural crest and PSM potential are not demonstrated. Conversely, Kee et al.^21^ supplement FGF8 and CHIR with additional signaling factors to obtain NMPs with trilineage potential to neural tube, neural crest, and PSM, but only at a single axial position. Because trade-offs between self-renewal, differentiation potential, and tunable RC patterning force a dedicated differentiation for every lineage–position pairing, an NMP-like differentiation approach capturing all three qualities is still needed to streamline generation of regionally matched lineages.

Here we report the optimization of regionally patterned NMP-like populations, and their differentiation to neural tube, neural crest, and PSM lineages. Building on prior work^21,26^, we identify FGF8 as necessary for uniform SOX2 and TBXT co-induction and show that substituting FGF2 during NMP maintenance reduces cost. Transient BMP and TGFβ inhibition during passaging preserves the TBXT expression normally lost upon single-cell reseeding, improving user-to-user reproducibility. The resulting platform supports trilineage competency across cervical, thoracic, and lumbar NMP-like cells, and we confirm that region-specific HOX codes are retained in the derived spinal neuroepithelium, neural crest, and PSM. This work provides a modular foundation for systematic optimization of downstream lineage specification.

## METHODS

### Human pluripotent stem cell maintenance

H9 (WA09, WiCell, XX) hESCs (passage 35-45), iPS(IMR90)-4 (IMR90-D, WiCell, XX), or KOLF2.1J (JIPSC001000, The Jackson Laboratory, XY) were maintained in E8 media on Cultrex Reduced Growth Factor coated 6 well plates at 37 °C with 5% CO_2_. Cells were passaged when colonies reached 60-70% confluency. First, cells were washed in 2 mL dPBS with no calcium or magnesium (Gibco), then 2 mL of pre-warmed Versene (Gibco) was added and wells incubated at 37 °C for 5 minutes. Versene was aspirated and fresh E8 media containing CEPT cocktail (50 nM Chroman-1(Tocris), 5 µM Emricasan (Selleck), 1X Polyamine (Tocris) and 700 nM Trans-ISRIB (Tocris)) was used to dislodge colonies and passage at a 1:12, 1:15, or 1:20 ratio. E8 media was replaced daily, and proper colony formation and cell morphology was monitored daily. Mycoplasma testing was performed monthly using MycoAlert Mycoplasma Detection kit according to manufacturer’s instructions. Sterility was monitored routinely by visual inspection for signs of bacterial or fungal contamination.

### Neuromesodermal progenitor-like cell (NMP) differentiation

NMP differentiation was performed by three separate operators. On Day −1, hPSCs at 80%-90% confluence were dissociated by washing once with 2 mL dPBS (Gibco), then adding 1 mL pre-warmed Accutase (Millipore Sigma) per well and incubating for 6 min on an orbital shaker at 37°C. The cell suspension was quenched with media, and remaining adherent cells were gently detached by trituration. Cells were centrifuged at 300 x g for 5 minutes, resuspended in E8 media containing CEPT cocktail, and counted using a Countess II Automated Cell Counter (Thermo Fisher). Cells plated at 1.5×10^5^ cells/cm^2^ in 2 mL E8 with CEPT cocktail on Cultrex-coated 6-well plates. On Day 0, media was replaced with 4 mL E6 media (Gibco), and on Day 1 media was replaced with 4 mL E6 media with 200 ng/mL FGF8b (Well Biosciences). On Day 2, cells were singularized with Accutase and replated (H9 and IMR90-D: 3.5×10^5^ cells/cm^2^, KOLF2.1J: 2.5×10^5^ cells/cm^2^) in E6 with CEPT cocktail, 200 ng/mL FGF8b, and 3 μM CHIR99021 (Fisher Scientific) on Cultrex-coated 6 well plates. We designate the beginning of CHIR treatment as “HK0”, the 0 hour timepoint where *HOX* gene propagation is initiated. Depending on the desired rostrocaudal (RC) identity at any time thereafter, NMPs could be cryopreserved (10 million cells/bank) directly or media replaced with lineage-specific differentiation factors.

On Day 3 (HK24), the media was replaced with fresh E6 containing 200 ng/mL FGF8b and 3 μM CHIR99021. At Day 4 (HK48), media was switched to 4 mL E6 containing 50 ng/mL FGF2 and 3 μM CHIR99021. On Day 5 (HK72), NMPs were singularized and plated (H9 and IMR90-D: 4.5×10^5^ cells/cm^2^, KOLF2.1J: 3.5×10^5^ cells/cm^2^) in 4 mL E6 media containing 50 ng/mL FGF2, 3 μM CHIR99021, CEPT cocktail, and KASH factors (1 μM K02288, 10 μM A83-01, 1 μM SIS3, and 50 ng/mL Heparin sodium salt) on Cultrex-coated 6 well plates. On Day 6 (HK96), media was replaced with 4 mL E6 containing 50 ng/mL FGF2 and 3 μM CHIR99021. On Days 7 (HK120) and 8 (HK144), media was replaced with E6 media containing 50 ng/mL FGF2, 3 μM CHIR99021, 30 ng/mL GDF11 (Peprotech) and 1 μM dorsomorphin (Tocris).

### Cryopreserving and thawing NMPs

NMPs were cryopreserved at different timepoints to obtain populations with discrete *HOX* profiles for downstream differentiation studies. Cells were washed once with 2 mL dPBS (Gibco), then dissociated with 1 mL pre-warmed Accutase (Millipore Sigma) for 12 min on an orbital shaker at 37 °C with 5% CO_2_. The cell suspension was quenched with media, and remaining adherent cells were gently detached by trituration. Cells were centrifuged at 300 x g for 5 minutes and counted using a Countess II Automated Cell Counter (Thermo Fisher). Approximately 10 million cells/mL were resuspended in E6 media with CEPT cocktail, then 20% DMSO in E6 was added dropwise to a final concentration of 10% DMSO. Vials containing 1mL of cells were frozen in a CoolCell container (Corning) at −80 °C overnight to achieve a −1 °C/min rate of cooling and stored long-term in liquid nitrogen.

To thaw NMPs for lineage-specific differentiation, cryovials were partially thawed in a 37 °C bead bath until approximately 75% thawed, then transferred to a biosafety cabinet. 1 mL of the desired base media (E6 for spinal and neural crest lineages; DMEM/F-12, HEPES for mesodermal lineage) was added dropwise to the cryovial and further diluted with 2 mL base media. Cells were spun down at 300 x g for 5 min, counted and assessed for viability using a Countess automated cell counter, and resuspended at the desired seeding density in the appropriate differentiation media containing CEPT cocktail and KASH factors.

### Spinal progenitor (SP) differentiation and dorsoventral patterning

Cryopreserved HK72-, HK120-, and HK168-NMPs were thawed and plated at 5×10^5^ cells/cm^2^ in 0.5 mL E6 media containing CEPT cocktail, KASH factors, 1 µM retinoic acid (RA), 10 µM SB431542 (SB), and 100 nM LDN193189 (LDN) on Cultrex-coated 24-well plates. For the next two days, media was replaced with 0.5 mL E6 media containing 1 µM RA, 10 µM SB, and 100 nM LDN. After spinal patterning, cells were fixed and stained or transitioned to dorsal or ventral patterning media for an additional 4 days. To pattern toward dorsal spinal cord progenitors (dPs), SPs were cultured in 1 mL E6 media containing 100 nM RA, 1 µM cyclopamine (Cyc), and 20 ng/mL bone morphogenetic protein 4 (BMP4) for one day; for the following three days, 1 mL dorsal patterning media without BMP4 was refreshed daily. To pattern toward ventral spinal cord progenitors (vPs), SPs were cultured in E6 media containing 100 nM RA, 0.5 µM smoothened agonist (SAG), and 0.5 µM purmorphamine (Pur) with media changed daily.

### Presomitic mesoderm (PSM) differentiation

Cryopreserved HK72-, HK120-, and HK168-NMPs were thawed and plated at 2.5×10^5^ cells/cm^2^ in DMEM/F-12, HEPES (Gibco) containing CEPT cocktail, KASH factors, 1X N2 supplement (Thermo Fisher), 1X B27 supplement (Thermo Fisher), 10 µM CHIR, and 40 ng/mL FGF2 on Cultrex-coated 24-well plates. DMEM/F-12 containing 10 µM CHIR and 40 ng/mL FGF2 was replaced daily for an additional 3 days. After PSM patterning, cells were fixed and stained, or transitioned to maturation media to generate myogenic cells for an additional 90 days. PSM progenitors were matured in DMEM/F-12 containing 1X N2, 1X B27, 10 ng/mL hepatocyte growth factor (HGF), and 2 ng/mL insulin-like growth factor 1 (IGF-1), and passaged when 70-80% confluent at 1:4 using Accutase.

### Neural crest progenitor (NCP) differentiation

Cryopreserved HK72-, HK120-, and HK168-NMPs were thawed and plated at 5×10^5^ cells/cm^2^ in 0.5 mL E6 media containing CEPT cocktail, KASH factors, and 5 ng/mL BMP4 on Cultrex-coated 24-well plates. E6 media with 5 ng/mL BMP4 was refreshed daily for an additional 2 days. NCPs were fixed and stained after patterning.

### Real-time quantitative PCR (RT-qPCR)

Cells were washed once with dPBS, singularized with pre-warmed Accutase, and incubated at 37 °C with 5% CO_2_ on an orbital shaker until all cells were in suspension. Cells were collected, pelleted, and the supernatant was removed. TRIzol reagent (Fisher Scientific) was used to isolate RNA according to the manufacturer’s instructions. 1 µg of RNA was used to synthesize complementary DNA in a 20 µL reaction using the SuperScript IV First-Strand Synthesis System (Thermo Fisher) with oligo(dT) priming. TaqMan Gene Expression Assays and Gene Expression Master Mix (Thermo Fisher) (see Key Resources Table) were used for single plex real-time PCR in 20 µL reactions containing 1 µL of cDNA, run in technical duplicate on a QuantStudio 3 instrument using standard 96-well plates. The thermal protocol consisted of hold at 50°C for 2 minutes, hold at 95°C for 10 minutes, and 40 cycles of denature at 95°C for 15 s and anneal/extend at 60°C for 60 s. Gene expression was normalized to RPS18 and fold change was calculated using the 2^-ΔΔCt method for n = 4 biological replicates, reported as mean ± SD.

### Immunocytochemistry (ICC)

IMR90-D and KOLF2.1J NMPs were thawed and plated at 3.5×10^5^ cells/cm^2^ in 0.5 mL E6 media containing CEPT cocktail and KASH factors for 4 hours on glass bottom, Matrigel coated plates. Cells were washed once in dPBS (Gibco) and fixed with 4% paraformaldehyde for 10 minutes at room temperature (RT). Cells were blocked in Tris-buffered saline (Thermo Fisher) with 5% normal donkey serum (Sigma-Aldrich) and 0.3% Triton X-100 (Sigma-Aldrich) (TBS-DT) for 1 hour at RT. Cells were incubated in primary antibodies (see Key Resources Table) diluted in TBS-DT overnight at 4 °C. The next day, primary antibodies were washed off with TBS and 0.3% Triton X-100 (TBS-T) three times. Cells were then incubated with AlexaFluor secondary antibodies (Invitrogen) at 1:500 in TBS-DT for one hour at RT, then washed twice with TBS for 15 minutes on a shaker. A 1:2000 DAPI (4′,6-diamidino-2-phenylindole; Thermo Fisher) solution was added to cells for 10 minutes, followed by a final 15-minute TBS wash. Cells were mounted using ProLong Gold Antifade reagent (Thermo Fisher). Images were taken on a Molecular Devices ImageXpress Micro Confocal High-Content Imaging System or a Thermo Fisher Scientific EVOS M5000.

### Cellpose /Cellprofiler pipeline image quantification

To quantify ICC images, we developed a CellProfiler (ver.4.2.8) pipeline incorporating a Cellpose (ver. 2.3.2) plugin for image segmentation. Three fields of view per replicate and condition were analyzed. Single-wavelength TIF images were imported into Cellpose and categorized by wavelength (e.g., w1 = DAPI channel). Cellpose segmented cells based on the DAPI channel using the cyto2 detection mode (expected object diameter 30, cell probability threshold 0, minimum size 15, flow threshold 0.6). Thresholding for each fluorophore was performed using minimum cross-entropy with a threshold correction factor of 1.1 (stricter). Co- and tri-positivity were assessed concurrently using an AND logic statement within CellProfiler. Cell positivity was calculated as the number of cells passing the threshold(s) out of total DAPI+ cells.

### Bulk RNA sequencing and bioinformatics analysis

Total RNA for bulk RNA sequencing was isolated as described for RT-qPCR from hPSCs, NMPs (n = 2) and region-specific SPs, dPs, vPs, PSMs, and NCPs (n = 1). Novogene performed RNA poly-A enrichment, library preparation, and sequencing on a NovaSeq X Plus (150 bp paired-end reads). The nf-core/rnaseq pipeline was used to preprocess reads with FastQC, align reads to the hg38 human reference genome with STAR, and quantify reads with Salmon to produce a gene count matrix. In RStudio (ver. 2024.12.0+467) we generated variance-stabilizing transformation (VST) counts with DESeq2 for heatmap visualization (pheatmap) and principal component analysis (PCA; PCAtools). Ribosomal, mitochondrial, antisense, and long non-coding RNA genes were removed prior to PCA, and the analysis used the top 500 variable genes. *HOX* genes and genes of interest by condition were plotted using pheatmap. To examine changes in gene expression across matched HK timepoint pairs, we calculated the difference in VST counts between downstream lineage and NMP (or dP/vP and SP). The nf-core/differentialabundance pipeline was used to pool samples by lineage and perform DESeq2. Differential gene expression matrices were filtered for genes with padj < 0.05 and log2 fold change > 0. We performed gene ontology (GO) enrichment analysis with clusterProfiler and plotted the top 5 significant gene sets (padj < 0.05) as compared to NMPs.

### Statistical analysis

Statistical analyses were performed using JMP Student Edition (ver. 18.2.8, SAS Institute). Homogeneity of variances was confirmed with Levene’s test, and normality of residuals was assessed with the Shapiro-Wilk test. Differences between groups were assessed by one-way ANOVA followed by Tukey’s HSD post-hoc test for pairwise comparisons. Data are presented as mean ± SD; p < 0.05 was considered significant. Biological replicates are defined as differentiations from different hPSC passages to the specified cell type.

## RESULTS

### Optimization of region-specific NMP-like cells with discrete HOX expression profiles

Building on our prior finding that culturing NMPs in CHIR, FGF8, and GDF11 for up to 216 hours promotes collinear *HOX* activation to generate cervical through lumbosacral identities^20^, our goal was to extend this spinal differentiation platform to support trilineage differentiation. We first asked whether FGF2 could substitute for FGF8 in our established protocol^20,26^, as FGF8 is a cost-limiting reagent. FGF2 predominates in published NMP methods^4,7,8,10,22,27–29^, generating trunk NMPs faster than our approach (3 vs. 5 days) and at lower cost due to widespread use of FGF2 in hPSC maintenance. However, FGF2-based approaches typically achieve <70% differentiation efficiency, requiring purification of terminal products^7,10,30^. Conversely, FGF8-based protocols reach >95% efficiency^20,26^. Direct substitution of FGF8 with FGF2 predictably reduced NMP induction efficiency with heterogeneous localization of TBXT and SOX2 (Fig. S1B). However, initiating differentiation with FGF8 for the first 48 hours of CHIR treatment, then switching to FGF2 for maintenance, preserved FGF8-based induction efficiency after 72 hours of CHIR exposure (HK72) while reducing overall cost (Fig. 1A). However, we found that FGF2 culture exacerbated the progressive loss of TBXT expression in NMPs upon passaging (Fig. S1C)

**Fig 1.**
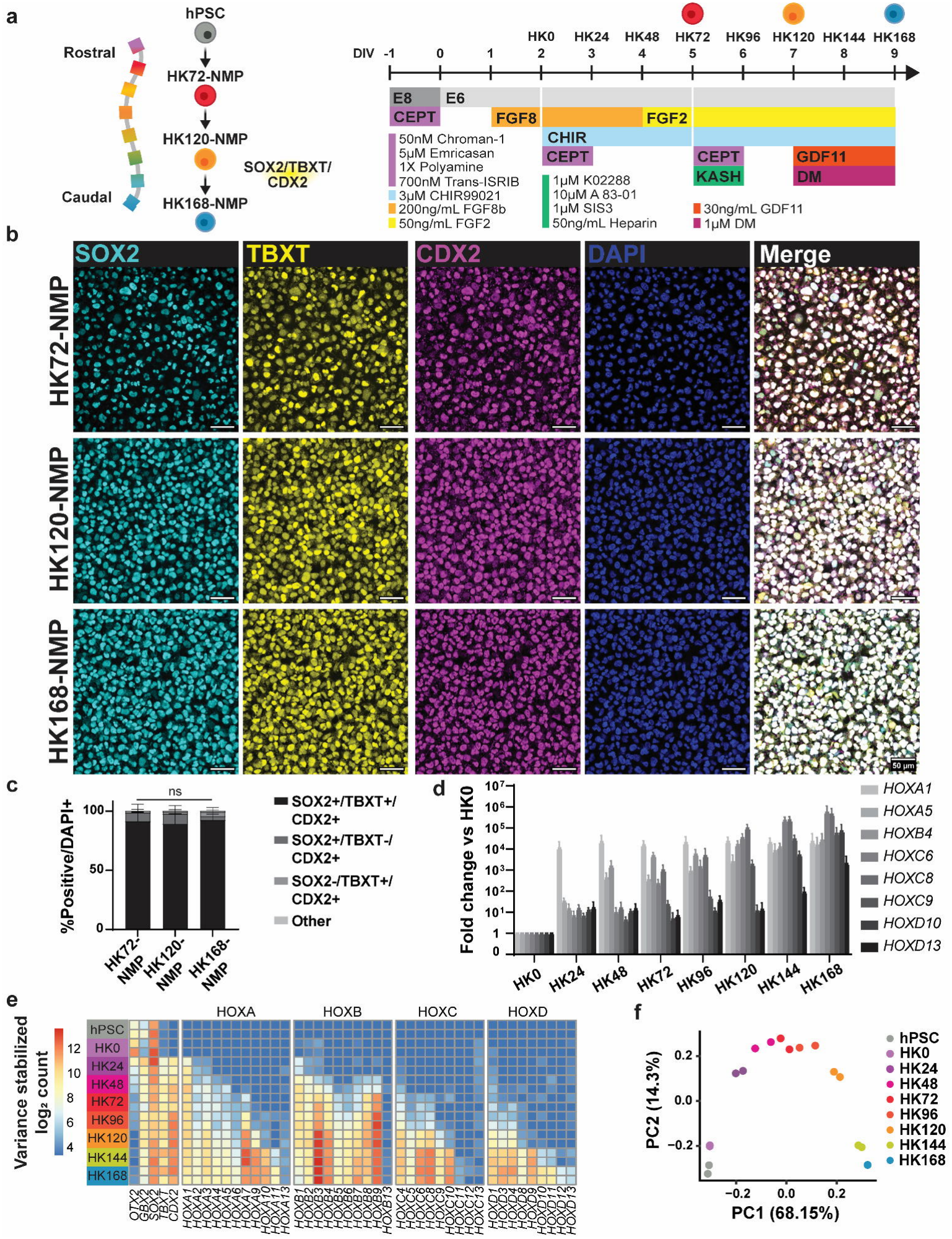
- Generation of positionally defined neuromesodermal progenitor-like cells from human pluripotent stem cells. (A) NMP and downstream lineage schematic, starting from hPSCs. NMP specification proceeds in a rostral to caudal manner using FGF and Wnt signaling. (B) Schematic of the NMP differentiation protocol. hPSCs are seeded in E8 media with CEPT on day −1, and transitioned to E6 media at day 0. FGF8 is supplemented from day 1 to 4 to initiate FGF signaling. CHIR is added at day 2. FGF2 replaces FGF8 at day 4 and remains for the remainder of the protocol. HK72-NMPs can be cryopreserved at day 5 before reseeding. On day 5, cells are reseeded with -CEPT cocktail and KASH factors. HK120-NMPs can be cryopreserved at day 7 prior to GDF11 and dorsomophin (DM) addition. HK168-NMPs are generated by further addition of GDF11 and DM from day 7, with cryopreservation at day 9. Breaks indicate singularized cell reseeding timepoints. (C) Representative immunofluorescence images (40X) of NMPs stained for SOX2 (cyan), TBXT (yellow), CDX2 (magenta), and DAPI (blue) across HK72-, HK120-, HK168-NMP populations. Merged channel shown in rightmost column. Scale = 50 μm (D) Quantification of NMP identity by counting cell marker positivity. Percentage of SOX2+/TBXT+/CDX2+ cells across HK72-(91.4% ± 7.5%), HK120-(89.2% ± 8.7%), HK168-(92.5% ± 5.1%) NMPs. Data represent mean ± SD, n=6 independent biological replicates, ANOVA, Tukey’s post-hoc test. (E) Temporal HOX gene expression by RT-qPCR across NMP differentiation timeline. Fold change gene expression (2^-ΔΔCt) relative to HK0. Data represent mean ± SD, n=6 independent biological replicates. (F) Heatmap of variance stabilized log2 gene counts for *HOX* genes every 24 hrs, n=2 biological replicates. (G) PCA of RNA-seq data from NMP differentiation every 24hrs including top 500 most variable genes. Color denotes timepoint with n=2 biological replicates. HK168-NMP points overlap.

To preserve SOX2^+^/TBXT^+^/CDX2^+^ expression, we supplemented passaging media with a subset of factors identified by Kee et. al.—K02288 (BMP receptor kinase inhibitor), A83-01 (ALK5 inhibitor), SIS3 (SMAD3 inhibitor), and heparin^31–34^—which we refer to as “KASH” supplement. Under these conditions, we observed robust SOX2⁺/TBXT⁺/CDX2⁺ co-expression in NMPs exposed to CHIR for 72 hours (HK72-NMPs: 91.4% ± 7.5%), 120 hours (HK120-NMPs: 89.2% ± 8.7%), and 168 hours (HK168-NMPs: 92.5% ± 5.1%) (Fig. 1B,C,S2A,B). The SOX2⁺/TBXT⁻/CDX2⁺ and SOX2⁻/TBXT⁺/CDX2⁺ fractions reflect default neural or mesodermal program programs respectively, indicating an overall higher neural competence across timepoints (Fig.1C). Importantly, the proportion of SOX2⁺/TBXT⁺/CDX2⁺ cells met or exceeded that of other well-cited protocols^4,26^, demonstrating that sequential FGF8 to FGF2 use, paired with KASH supplementation during passaging, could reduce differentiation cost without compromising NMP yield.

We performed RT-qPCR and bulk RNA sequencing at 24-hour intervals throughout the optimized protocol to assess NMP transcriptional bias and verify time-dependent, collinear *HOX* activation (Fig.1D,E). We observed the cortical neural progenitor marker *OTX2* at HK0 and hindbrain marker *GBX2* at HK24 by RNA-seq before NMP marker gene expression becomes persistent (Fig. 1E,S2). All samples expressed key NMP marker genes (Fig.1E,S2), indicating shared identity with limited rostrocaudal transcriptional bias.

Notably, NMP *HOX* profiles were more caudal at similar timepoints than those produced with FGF8 alone^20,26^, suggesting that FGF2 might accelerate *HOX* progression (Fig. 1F). Lumbosacral *HOX10-HOX11* paralogs begin to be expressed by HK168. (Fig 1E, Fig S1C)^20^. Principal component analysis (PCA) showed an arced trajectory characteristic of time-resolved data, with tight clustering of biological replicates demonstrating reproducibility across differentiations (Fig. 1F). PC1 (68.15% of variance) was driven by *HOX* genes, *HOX* regulators, and early morphogen signaling genes (Fig.T1) with PC2 accounting for only 14.3% of variance. Together, these data demonstrate that our protocol generates NMP-like populations with and time-dependent *HOX* activation across the RC axis. We used cryopreserved HK72-, HK120-, and HK168-NMPs corresponding to cervical (*HOX5–8*), thoracic (*HOX8–9*), and lumbar (*HOX10–11*) identities respectively as the basis for downstream differentiation experiments.

### Differentiation of dorsal and ventral spinal progenitors from discrete regions

We previously demonstrated that region-specific NMPs could be differentiated to dorsal and ventral spinal lineages that retain *HOX* expression profiles^20^, and sought to assess whether our optimized NMPs maintained similar patterning capacity following cryopreservation (Fig.2A). HK72-, HK120-, and HK168-NMPs were thawed and treated with retinoic acid (RA) and dual SMAD inhibitors (SB/LDN)^35^ for 3 days to generate spinal progenitors (SP) (Fig. 2A), followed by exposure to BMP4 or Shh agonists for 4 days to induce dorsal (dP) or ventral progenitors (vP), respectively (Fig. 2A)^20^.

**Fig 2.**
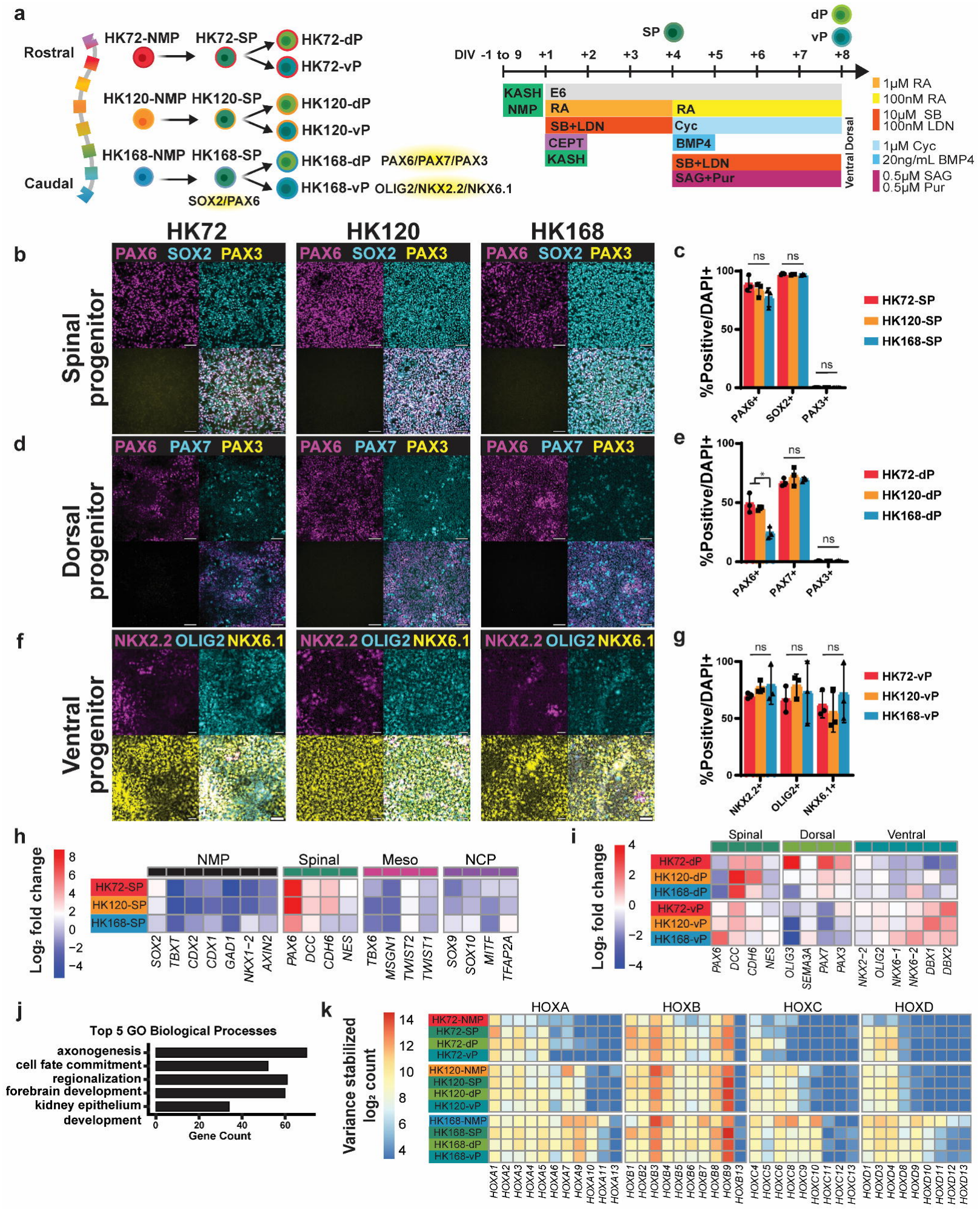
- Positionally defined NMP-like cells can be directed toward spinal progenitor, dorsal spinal progenitor, and ventral spinal progenitor fates across axial levels. (A) Lineage schematic with downstream populations and characteristic markers for spinal, dorsal, and ventral populations. Schematic of spinal, dorsal and ventral patterning protocols applied after KASH NMP differentiation. NMPs are transitioned into spinal progenitors over four days using E6, retinoic acid (RA), and SB+LDN, with CEPT and KASH supplementation at seeding on day 1. Dorsal spinal progenitors are specified by addition of BMP4, cyclopamine, and RA. Ventral spinal progenitors are specified by RA, SB+LDN and Pur+SAG. (B) Representative immunofluorescence images of spinal progenitors stained for PAX6 (magenta), SOX2 (cyan), and PAX3 (yellow) and merge (lower right) across conditions. Scale = 50 μm. (C) Quantification of spinal progenitor identity by counting. Percentage of PAX6+ (HK72-SP: 89.1% ± 6.9%, HK120-SP 84.2% ± 6.1%, HK168-SP (77.5% ± 8.1%), SOX2+ (HK72-SP: 97.6% ± 0.9%, HK120-SP: 97.1% ± 0.5%, HK168-SP (96.9% ± 0.5%) , and PAX3+ cells across conditions. Data represent mean ± SD, n=3 independent biological replicates. ns, not significant; one-way ANOVA, Tukey’s post-hoc test. (D) Representative immunofluorescence images of dorsal spinal progenitors stained for PAX6 (magenta), PAX7 (cyan), and PAX3 (yellow) across conditions. Scale = 50 μm. Representative of n=3 independent biological replicates. (E) Quantification of dorsal spinal progenitor identity by counting. Percentage of PAX6+, PAX7+, and PAX3+ cells across conditions. %PAX7+: HK72-dP: 67.1% ±3.3%, HK120-dP: 72.4% ± 7.9%, HK168-dP 69.7% ± 1.8%. Data represents SD, n=3 independent biological replicates. One-way ANOVA with Tukey’s post hoc test. (F) Representative immunofluorescence images of ventral spinal progenitors stained for NKX2.2 (magenta), OLIG2 (cyan), and NKX6.1 (yellow) across conditions. Scale bars, 50 μm. Representative of n=3 independent biological replicates. (G) Quantification of ventral spinal progenitor identity by counting. Percentage of NKX6.1+, OLIG2+, and NKX2.2+ cells across conditions. %OLIG2+: HK72-vP: 66.6% ± 11.5%, HK120-vP: 78.6% ± 10.3%, HK168-vP 72.9% ± 27.4%. %NKX6.1+: HK72-vP: 62.0% ± 11.6%, HK120-vP: 55.4% ± 17.5%, HK168-vP 71.8% ± 25.3%, and %NKX2.2+: HK72-vP: 70.0% ± 2.4%, HK120-vP: 77.4% ± 5.4%, HK168-vP 79.1% ± 16.7%. Data represent mean ± SD, n=3 independent biological replicates (H) Log_2_ fold change difference in marker expression between spinal lineages and matched NMP RC population for characteristic NMP, spinal, mesodermal, and neural crest genes. (I) Log_2_ fold change difference in marker expression between spinal and matched NMP RC population; dorsal and ventral marker difference compared to matched spinal population. (J) Top 5 GO Biological processes for enriched gene sets in the spinal lineage compared to NMP. (K) Variance stabilized log_2_ count comparing NMP HOX gene profile to matched spinal, dorsal, and ventral populations.

Spinal progenitors robustly expressed SOX2 (HK72-SP: 97.6%+/-0.9, HK120-SP: 97.1%+/-0.5, HK168-SP: 96.9%+/-0.5) and PAX6 (HK72-SP: 89.1%+/-6.9, HK120-SP: 84.2%+/-6.1, HK168-SP: 77.5%+/-8.1) with negligible PAX3+ cells indicative of myogenic contaminants or inadvertent dorsalization (Fig. 2B,C). Bulk RNA-seq confirmed upregulation of spinal markers at the expense of NMP, mesodermal, or neural crest genes (Fig 2H). Dorsal progenitors expressed PAX7 (HK72-dP: 67.1% ± 3.3, HK120-dP: 72.4% ± 7.9, HK168-dP: 69.7% ± 1.8), but not PAX3, indicative of dI1/dI2/dI3 differentiation potential^36^. Ventral progenitors expressed a mix of markers including OLIG2 (HK72-vP: 66.6% ± 11.5, HK120-vP: 78.6% ± 10.3, HK168-vP: 72.9% ± 27.4), NKX6.1 (HK72-vP: 62.0% ± 11.6, HK120-vP: 55.4% ± 17.5, HK168-vP: 71.8% ± 25.4) and NKX2.2 (HK72-vP: 70.0% ± 2.4, HK120-vP: 77.4% ± 5.4, HK168-vP: 79.1% ± 16.7) (Fig. 2F,G), indicating broad V0/V1/V2/pMN/V3 differentiation potential^37^. Notably, dorsoventral differentiation efficiencies were comparable across region-specific NMP populations, unlike previous observations where optimization was required to achieve similar degrees of patterning^20^. However, bulk RNA-seq showed some variance between HK72, HK120, and HK168 regions in dorsal and ventral gene expression, perhaps indicative of latent differentiation bias (Fig. 2I). GO Biological Process enrichment comparing spinal lineages to NMPs confirmed upregulation of pathways for axonogenesis, regionalization, and cell fate commitment. (Fig.2J). Finally, HOX profiles across spinal populations were comparable to those of the NMPs from which they derived. Together, these data indicate that NMPs retain spinal lineage competency and RC identity and can be further patterned to dorsal or ventral spinal cord, with comparable efficiency across regions without specific optimization.

### Differentiation of presomitic mesodermal progenitors from discrete regions

NMPs have been used to generate self-organizing neuromuscular organoids that recapitulate myogenesis and form functional neuromuscular junctions *in vitro*^27,38^, and activating Wnt and FGF in adherent NMPs has been shown to drive differentiation to TBX6+ PSM progenitors^39,40^. We therefore evaluated whether our region-specific HK72-, HK120-, and HK168-NMPs retained mesodermal competence when cultured in media containing high CHIR and FGF2 for 4 days (Fig. 3A)^21,41^. Cell clusters robustly expressed TBX6 (HK72-PSM (75.9% ± 2.6), HK120-PSM (80.3% ± 4.0), and HK168-PSM (68.4% ± 6.0)) (Fig. 3C) , though we observed cell death in all conditions. We attributed compromised cell viability to the abrupt change in basal media composition that could be optimized through titration in the future. We matured the HK168-PSM (Fig. S3A) population for 90 days and observed characteristic actin banding by brightfield microscopy (Fig. S3B), positive sarcomeric alpha-actinin (SAA) staining (Fig.3D) consistent with skeletal muscle differentiation. Bulk RNA-seq of region-specific PSMs showed upregulation of mesenchymal transcriptional regulators^42^ and maintenance of NMP genes associated with mesodermal lineage, though neural *SOX2* and *NKX1.2* were expectedly downregulated (Fig. 3E). GO enrichment confirmed acquisition of mesodermal identity compared to NMPs, with the strongest enrichment for muscle tissue development and mesenchyme development pathways (Fig. 3F). *HOX* expression was comparable between originating NMPs and PSM cultures (Fig. 3G), indicating maintenance of positional identity through induction. Together, these data demonstrate that region-specific NMPs generated by our protocol can be directed toward region-matched PSM progenitors, establishing a basis for downstream differentiation to sclerotome, myotome, and dermatome lineages.

**Fig 3.**
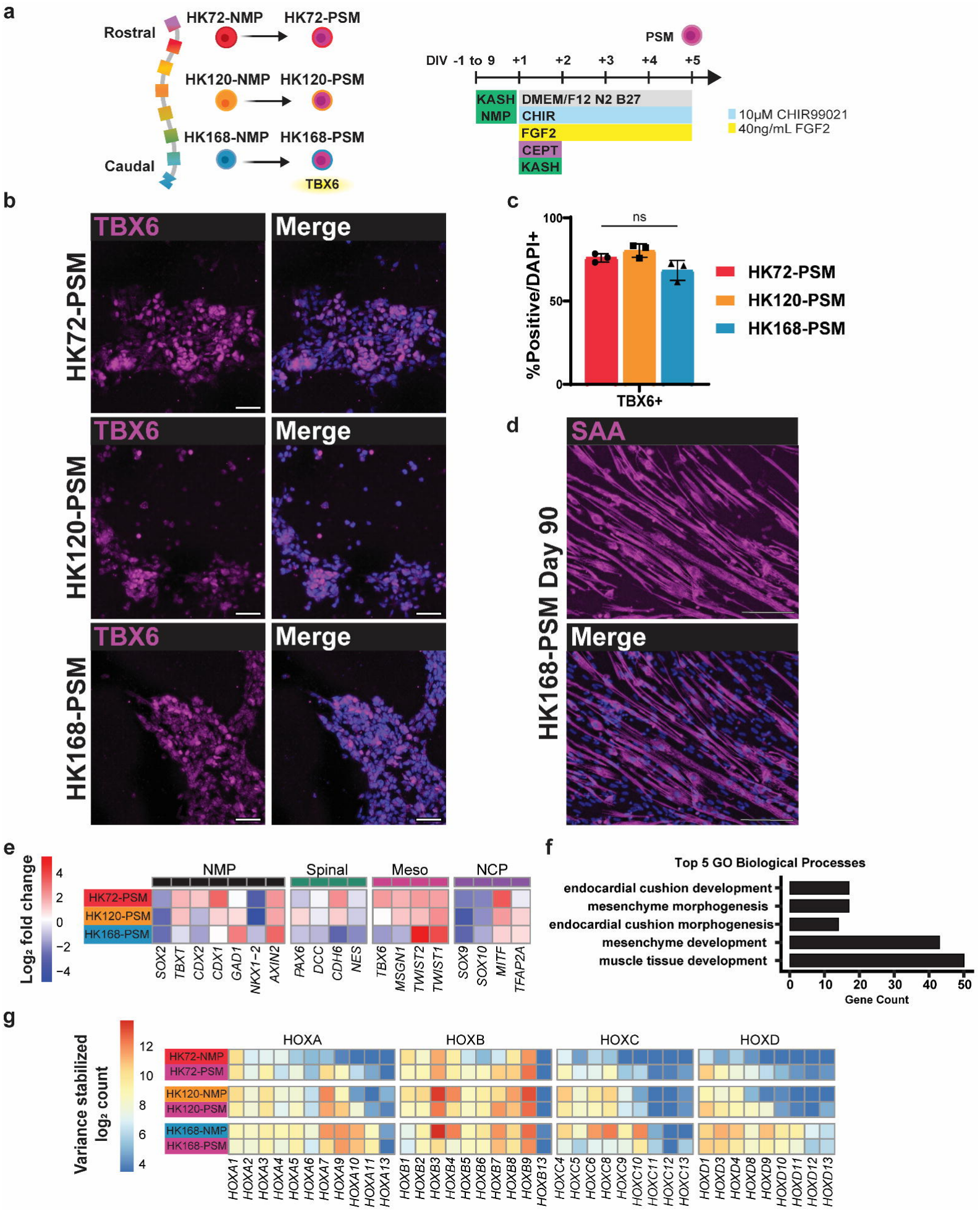
- **Positionally defined NMP-like cells retain mesodermal competence.** (A) Lineage schematic with characteristic markers for presomitic mesoderm. Schematic of the mesodermal progenitor differentiation protocol after KASH NMP differentiation. NMPs are seeded for PSM differentiation over four days using DMEM N2B27 supplemented with CHIR and FGF2, with CEPT and KASH added at day 1. (B) Representative immunofluorescence images of HK72-PSM, HK120-PSM, and HK168-PSM stained for TBX6 (magenta). Scale = 50um. (C) Quantification of PSM identity by counting. Percentage of TBX6+ cells out of total DAPI+ cells. Data represent mean ± SD, n=3 independent biological replicates. ns, not significant, one-way ANOVA with Tukey’s post-hoc test. (D) Maturation of HK168-PSM into sarcomeric alpha actinin (SAA) positive myocytes at day 90. (E) Log_2_ fold change in PSM lineage compared to matched NMP RC population for characteristic NMP, spinal, mesodermal, and neural crest genes. (F) Top 5 GO Biological Processes for enriched gene sets in the PSM lineage compared to NMPs. (G) Variance stabilized log_2_ count comparing NMP HOX gene profile to matched PSM population.

### Differentiation of neural crest cells from discrete regions

Only recently has consensus emerged that trunk and sacral neural crest arise from NMPs, differentiating via a developmental pathway distinct from cranial and vagal populations^17,43^. These caudal neural crest populations retain distinct *HOX* codes corresponding to the segment of origin regardless of subsequent migration^23,44,45^. hPSC-derived NMP or NMP-like cells have been used to make neural crest progenitors (NCPs) capable of dorsal root ganglion neurons^46^, sympathetic^17,47–49^ and parasympathetic neurons^50,51^, enteric neurons^17^, and Schwann cells^27,52^ for disease modeling and regeneration applications^53^. To determine whether our region-specific HK72-, HK120-, and HK168-NMPs retain neural crest competency, we applied BMP4 to cultures for 4 days (Fig. 4A)^21^.

**Fig 4.**
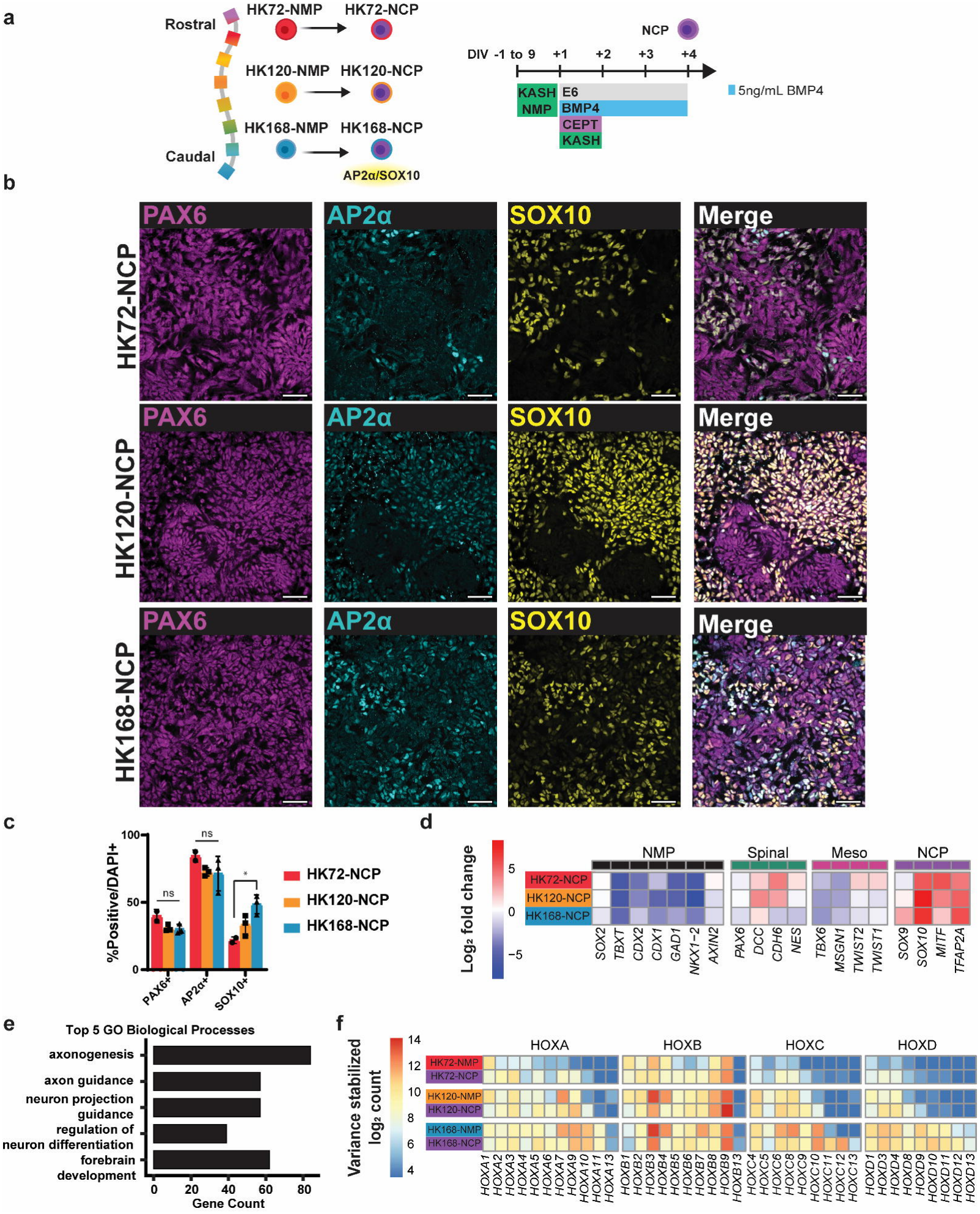
- Positionally defined NMP-like cells retain neural crest competence across axial levels. (A) Lineage schematic with key patterning factors and characteristic markers for neural crest progenitors. Schematic of the NCP differentiation protocol. NMPs are seeded for NCP differentiation for four days using E6 and BMP4, with CEPT and KASH supplementation on day 1. (B) Representative immunofluorescence images of NCP stained for PAX6 (magenta), AP2α (cyan), and SOX10 (yellow) across defined RC positions. Scale = 50 μm. (C) Quantification of NCP identity by counting. Percentage of PAX6+, AP2alpha+, and SOX10+ cells across RC conditions. Data represent mean ± SD, n=3 independent biological replicates. ns, not significant, one-way ANOVA with Tukey’s post-hoc test. (D) Log_2_ fold change in NCP lineage compared to matched NMP RC population for characteristic NMP, spinal, mesodermal, and neural crest genes. (E) Top 5 GO Biological Processes for enriched gene sets in the NCP lineage compared to NMPs. (F) Variance stabilized log_2_ count comparing NMP HOX gene profile to matched NCP population.

Across all three conditions, cultures expressed the pan-neural crest marker AP2α (HK72-NCP: 84.4% ± 4.6, HK120-NCP: 72.7% ± 3.1, HK168-NCP: 71.3% ± 12.8), confirming neural crest induction (Fig. 4B,C). A subset of NCPs also expressed SOX10 (HK72-NCP: 21.9% ± 2.5, HK120-NCP: 33.2% ± 7.7, HK168-NCP: 48.6% ± 7.0), which marks migratory NCPs. Notably, the neuroepithelial marker PAX6 (HK72-NCP: 39.8% ± 5.0, HK120-NCP: 30.8% ± 2.4, HK168-NCP: 30.1% ± 3.5) marker was also expressed, indicating a mixed spinal population and incomplete neural crest specification. Bulk RNA-seq across cultures showed elevated expression of neural crest-associated genes^54,55^ with some spinal markers also expressed, consistent with the mixed differentiation (Fig. 4D), GO enrichment comparing NCPS to NMPs identified axonogenesis, forebrain development, axon guidance, neuron projection guidance, and regulation of neuron differentiation as the top enriched terms (Fig. 4E). The prominence of axon- and neuron-related terms likely reflects the presence of neuroepithelial gene expression and overlap between neural crest and peripheral neuron gene programs within GO annotations. *HOX* expression was comparable between originating NMP-like cells and NCPs (Fig.4F); *HOX12*/*13* paralogs begin to be activated, but generating robust sacral neural crest—a source of more caudal enteric lineages—would require further NCC protocol optimization. Together, these data indicate that region-specific NMP-like populations retain neural crest lineage competency, though further optimizations are required to enhance NCP differentiation efficiency and acquisition of sacral NCPs.

## DISCUSSION

The use of hPSC-derived NMPs to generate spinal, musculoskeletal, and neural crest derivatives has expanded dramatically in recent years, but disparate methods have made it difficult for groups to work from a common, positionally defined starting point. Approaches that produce NMPs less efficiently propagate that inefficiency into downstream lineages and often cannot resolve discrete segments along the body axis or achieve matched positional identity, owing to the structure of the protocols themselves. This limitation is especially consequential for 2D adherent culture systems, such as those used for new approach methodologies^56^ or cell therapies, where tissues do not co-develop in an organoid context. The method described herein offers a direct way to generate, compare and co-culture region-specific NMP derivatives.

Our modular NMP-like differentiation platform pairs FGF8 induction with FGF2 maintenance and KASH factors to produce NMP-like cells with time-dependent HOX activation. While this makes it somewhat slower than methods that pattern hPSCs immediately with FGF2/CHIR^4^, the staged timing allows regions along the RC axis to be resolved by adjusting culture duration or the concentration of patterning factors. Combining FGF8 for induction with FGF2 for NMP maintenance also addresses the tradeoff between cost and differentiation efficiency. This protocol also enables single-cell reseeding during passaging steps, which reduces user-to-user variability relative to *en bloc* passaging typically used^26^. Region-specific NMPs have trilineage potential, producing region-matched spinal, mesodermal, and neural crest lineages at comparable differentiation efficiencies without further optimization. Because NMP lineage potential is retained, region-specific populations can be banked and differentiated later, facilitating quality control, experimental synchronization, and resource sharing.

While NMP induction was optimized, differentiation to downstream lineages was not; these experiments serve to demonstrate lineage competency rather than optimized endpoints. KASH factors were included post-thaw, which may have contributed to the lower differentiation efficiencies observed in neural lineages in particular^21^. We also used simplified lineage-specific protocols^21,24^, so the resulting differentiation efficiencies may be considered a lower bound to what is possible with attention to patterning factor combinations, concentrations, and timing. Transcriptomic analyses were performed as a single replicate to assess HOX genes and broad gene expression trends; more rigorous replication in optimized methods will be needed to determine whether region-specific differences in competency emerge in region-specific progenitor lineages or whether they remain broadly similar, as observed in NMPs.

We expect this method can serve as the starting population for many published protocols, with optimized lineage-specific methods appended downstream. Its retained trilineage potential should also make it useful for region-specific, multi-tissue organoids that capture circuit development and disease, where component tissues share a HOX code specifying anatomic region^11^. Because HOX codes may themselves confer some degree of fate determination^11,57^, a positionally matched starting population could prove informative here as well; for example, in deriving enteric populations with coordinating mesodermal target tissues. We also anticipate that this platform will be useful for modeling diseases with region-specific pathology, such as spinal cord injury^13,14^, spinal muscular atrophy^15^, ALS^16^, and Hirschsprung’s disease^17,18^, bringing us closer to understanding why onset and progression differs across these heterogeneous conditions and how to target personalized therapies.

## Supplemental information

Document S1. Figures S1-S2

## Resource availability

Lead contact: Nisha Iyer

Materials availability: No unique reagents were generated in this study.

Data and code availability: RNA-seq data are deposited at GEO accession GSE338799.

## Acknowledgements

This work was supported by NSF NSFGRFP2023348129 (E.L.P.), NIH 1F31NS153705-01 (E.L.P.), NSF NSFGRFP2025379137 (N.A.T.),NIH DP2NS140734-01 (N.R.I.), and Tufts Biomedical Engineering Department.

## Author contributions

1. E. L. P. – Investigation, Methodology, Visualization, Writing – original draft, Formal analysis
2. Z. L., N. A. T. – Investigation, Validation
3. B. H. P. – Investigation, Methodology, Formal analysis
4. N. M. – Investigation, Methodology
5. R. A. K., S. G. - Investigation
6. N. R. I. – Conceptualization, Methodology, Writing-original draft, Writing-review & editing, Supervision, Project administration, Funding acquisition

## Declaration of generative AI and AI-assisted technologies in the manuscript preparation process

During the preparation of this work, the author(s) used Claude (Sonnet5) in order to produce code associated with data visualization and sentence-level editing for clarity and concision. After using this tool/service, the author(s) reviewed and edited the content as needed and take(s) full responsibility for the content of the published article.

## References

1. Tzouanacou E, Wegener A, Wymeersch FJ, Wilson V, Nicolas JF. Redefining the Progression of Lineage Segregations during Mammalian Embryogenesis by Clonal Analysis. Developmental Cell. 2009;17(3):365–376. doi:10.1016/j.devcel.2009.08.002

2. Cambray N, Wilson V. Two distinct sources for a population of maturing axial progenitors. Development. 2007;134(15):2829–2840. doi:10.1242/dev.02877

3. Wilson V, Olivera-Martinez I, Storey KG. Stem cells, signals and vertebrate body axis extension. Development. 2009;136(12):2133. doi:10.1242/dev.039172

4. Gouti M, Tsakiridis A, Wymeersch FJ, et al. In Vitro Generation of Neuromesodermal Progenitors Reveals Distinct Roles for Wnt Signalling in the Specification of Spinal Cord and Paraxial Mesoderm Identity. PLOS Biology. 2014;12(8):e1001937. doi:10.1371/journal.pbio.1001937

5. Henrique D, Abranches E, Verrier L, Storey KG. Neuromesodermal progenitors and the making of the spinal cord. Development. 2015;142(17):2864–2875. doi:10.1242/dev.119768

6. Wymeersch FJ, Wilson V, Tsakiridis A. Understanding axial progenitor biology in vivo and in vitro. Development. 2021;148(4):dev180612. doi:10.1242/dev.180612

7. Tsakiridis A, Huang Y, Blin G, et al. Distinct Wnt-driven primitive streak-like populations reflect in vivo lineage precursors. Development. 2014;141(6):1209–1221. doi:10.1242/dev.101014

8. Cooper F, Gentsch GE, Mitter R, et al. Rostrocaudal patterning and neural crest differentiation of human pre-neural spinal cord progenitors in vitro. Stem Cell Reports. 2022;17(4):894–910. doi:10.1016/j.stemcr.2022.02.018

9. Amin S, Neijts R, Simmini S, et al. Cdx and T Brachyury Co-activate Growth Signaling in the Embryonic Axial Progenitor Niche. Cell Rep. 2016;17(12):3165–3177. doi:10.1016/j.celrep.2016.11.069

10. Frith TJR, Briscoe J, Boezio GLM. From signalling to form: the coordination of neural tube patterning. In: Current Topics in Developmental Biology. Elsevier; 2023:S0070215323000868. doi:10.1016/bs.ctdb.2023.11.004

11. Philippidou P, Dasen JS. Hox genes: choreographers in neural development, architects of circuit organization. Neuron. 2013;80(1):12–34. doi:10.1016/j.neuron.2013.09.020

12. Neijts R, Amin S, van Rooijen C, Deschamps J. Cdx is crucial for the timing mechanism driving colinear Hox activation and defines a trunk segment in the Hox cluster topology. Dev Biol. 2017;422(2):146–154. doi:10.1016/j.ydbio.2016.12.024

13. Sezer N, Akkuş S, Uğurlu FG. Chronic complications of spinal cord injury. World J Orthop. 2015;6(1):24–33. doi:10.5312/wjo.v6.i1.24

14. Hagen EM. Acute complications of spinal cord injuries. World J Orthop. 2015;6(1):17–23. doi:10.5312/wjo.v6.i1.17

15. Mentis GZ, Blivis D, Liu W, et al. Early Functional Impairment of Sensory-Motor Connectivity in a Mouse Model of Spinal Muscular Atrophy. Neuron. 2011;69(3):453–467. doi:10.1016/j.neuron.2010.12.032

16. Saberi S, Stauffer JE, Schulte DJ, Ravits J. “Neuropathology of amyotrophic lateral sclerosis and its variants.” Neurol Clin. 2015;33(4):855–876. doi:10.1016/j.ncl.2015.07.012

17. Fan Y, Hackland J, Baggiolini A, et al. hPSC-derived Sacral Neural Crest Enables Rescue in a Severe Model of Hirschsprung’s Disease. Cell Stem Cell. 2023;30(3):264–282.e9. doi:10.1016/j.stem.2023.02.003

18. Fattahi F, Steinbeck JA, Kriks S, et al. Deriving human ENS lineages for cell therapy and drug discovery in Hirschsprung disease. Nature. 2016;531(7592):105–109. doi:10.1038/nature16951

19. Mouilleau V, Vaslin C, Robert R, et al. Dynamic extrinsic pacing of the HOX clock in human axial progenitors controls motor neuron subtype specification. Development. 2021;148(6):dev194514. doi:10.1242/dev.194514

20. Iyer NR, Shin J, Cuskey S, et al. Modular derivation of diverse, regionally discrete human posterior CNS neurons enables discovery of transcriptomic patterns. Sci Adv. 2022;8(39):eabn7430. doi:10.1126/sciadv.abn7430

21. Kee N, Leboeuf M, Gómez S, et al. Posterior specification of multi-lineage axial assembloids from human pluripotent stem cells. bioRxiv. Preprint posted online August 30, 2024:2024.08.29.610410. doi:10.1101/2024.08.29.610410

22. Hackland JOS, Shelar PB, Sandhu N, et al. FGF Modulates the Axial Identity of Trunk hPSC-Derived Neural Crest but Not the Cranial-Trunk Decision. Stem Cell Reports. 2019;12(5):920–933. doi:10.1016/j.stemcr.2019.04.015

23. Frith TJ, Granata I, Wind M, et al. Human axial progenitors generate trunk neural crest cells in vitro. White RM, Morrison SJ, eds. eLife. 2018;7:e35786. doi:10.7554/eLife.35786

24. Sun P, Yuan Y, Lv Z, et al. Generation of self-renewing neuromesodermal progenitors with neuronal and skeletal muscle bipotential from human embryonic stem cells. Cell Reports Methods. Published online November 2024:100897. doi:10.1016/j.crmeth.2024.100897

25. Kelle D, Ugur E, Rusha E, et al. Capture of Human Neuromesodermal and Posterior Neural Tube Axial Stem Cells. bioRxiv. Preprint posted online March 29, 2024:2024.03.26.586760. doi:10.1101/2024.03.26.586760

26. Lippmann ES, Williams CE, Ruhl DA, et al. Deterministic HOX Patterning in Human Pluripotent Stem Cell-Derived Neuroectoderm. Stem Cell Reports. 2015;4(4):632–644. doi:10.1016/j.stemcr.2015.02.018

27. Faustino Martins JM, Fischer C, Urzi A, et al. Self-Organizing 3D Human Trunk Neuromuscular Organoids. Cell Stem Cell. 2020;26(2):172–186.e6. doi:10.1016/j.stem.2019.12.007

28. Turner DA, Hayward PC, Baillie-Johnson P, et al. Wnt/β-catenin and FGF signalling direct the specification and maintenance of a neuromesodermal axial progenitor in ensembles of mouse embryonic stem cells. Development. 2014;141(22):4243–4253. doi:10.1242/dev.112979

29. Metzis V, Steinhauser S, Pakanavicius E, et al. Nervous System Regionalization Entails Axial Allocation before Neural Differentiation. Cell. 2018;175(4):1105–1118.e17. doi:10.1016/j.cell.2018.09.040

30. Verrier L, Davidson L, Gierliński M, Dady A, Storey KG. Neural differentiation, selection and transcriptomic profiling of human neuromesodermal progenitor-like cells in vitro. Development. 2018;145(16):dev166215. doi:10.1242/dev.166215

31. Sanvitale CE, Kerr G, Chaikuad A, et al. A New Class of Small Molecule Inhibitor of BMP Signaling. PLOS ONE. 2013;8(4):e62721. doi:10.1371/journal.pone.0062721

32. Tojo M, Hamashima Y, Hanyu A, et al. The ALK-5 inhibitor A-83-01 inhibits Smad signaling and epithelial-to-mesenchymal transition by transforming growth factor-beta. Cancer Sci. 2005;96(11):791–800. doi:10.1111/j.1349-7006.2005.00103.x

33. Jinnin M, Ihn H, Tamaki K. Characterization of SIS3, a novel specific inhibitor of Smad3, and its effect on transforming growth factor-beta1-induced extracellular matrix expression. Mol Pharmacol. 2006;69(2):597–607. doi:10.1124/mol.105.017483

34. Ling L, Camilleri ET, Helledie T, et al. Effect of heparin on the biological properties and molecular signature of human mesenchymal stem cells. Gene. 2016;576(1 Pt 2):292-303. doi:10.1016/j.gene.2015.10.039

35. Chambers SM, Fasano CA, Papapetrou EP, Tomishima M, Sadelain M, Studer L. Highly efficient neural conversion of human ES and iPS cells by dual inhibition of SMAD signaling. Nat Biotechnol. 2009;27(3):275–280. doi:10.1038/nbt.1529

36. Rondon R, Hezez T, Richard Albert J, et al. Dual transcriptional activities of PAX3 and PAX7 spatially encode spinal cell fates through distinct gene networks. PLoS Biol. 2025;23(10):e3003448. doi:10.1371/journal.pbio.3003448

37. Lu DC, Niu T, Alaynick WA. Molecular and cellular development of spinal cord locomotor circuitry. Front Mol Neurosci. 2015;8. doi:10.3389/fnmol.2015.00025

38. Andersen J, Revah O, Miura Y, et al. Generation of Functional Human 3D Cortico-Motor Assembloids. Cell. 2020;183(7):1913–1929.e26. doi:10.1016/j.cell.2020.11.017

39. Chal J, Al Tanoury Z, Hestin M, et al. Generation of human muscle fibers and satellite-like cells from human pluripotent stem cells in vitro. Nat Protoc. 2016;11(10):1833–1850. doi:10.1038/nprot.2016.110

40. Loh KM, Chen A, Koh PW, et al. Mapping the Pairwise Choices Leading from Pluripotency to Human Bone, Heart, and Other Mesoderm Cell Types. Cell. 2016;166(2):451–467. doi:10.1016/j.cell.2016.06.011

41. Sudheer S, Liu J, Marks M, et al. Different Concentrations of FGF Ligands, FGF2 or FGF8 Determine Distinct States of WNT-Induced Presomitic Mesoderm. Stem Cells. 2016;34(7):1790–1800. doi:10.1002/stem.2371

42. Franco HL, Casasnovas J, Rodríguez-Medina JR, Cadilla CL. Redundant or separate entities?--roles of Twist1 and Twist2 as molecular switches during gene transcription. Nucleic Acids Res. 2011;39(4):1177–1186. doi:10.1093/nar/gkq890

43. Rothstein M, Bhattacharya D, Simoes-Costa M. The molecular basis of neural crest axial identity. Developmental Biology. 2018;444:S170–S180. doi:10.1016/j.ydbio.2018.07.026

44. Lawrence JEG, Roberts K, Tuck E, et al. HOX gene expression in the developing human spine. Nat Commun. 2024;15(1):10023. doi:10.1038/s41467-024-54187-0

45. Vong KI, Alvarez YD, Zhang Q, et al. Developmental organization of sensory and sympathetic ganglia. Nature. 2026;654(8119):734–743. doi:10.1038/s41586-026-10313-0

46. Hoelting L, Klima S, Karreman C, et al. Stem Cell-Derived Immature Human Dorsal Root Ganglia Neurons to Identify Peripheral Neurotoxicants. Stem Cells Transl Med. 2016;5(4):476–487. doi:10.5966/sctm.2015-0108

47. Hackland JOS, Shelar PB, Sandhu N, et al. FGF Modulates the Axial Identity of Trunk hPSC-Derived Neural Crest but Not the Cranial-Trunk Decision. Stem Cell Reports. 2019;12(5):920–933. doi:10.1016/j.stemcr.2019.04.015

48. Wu HF, Yu W, Saito-Diaz K, et al. Norepinephrine transporter defects lead to sympathetic hyperactivity in Familial Dysautonomia models. Nat Commun. 2022;13(1):7032. doi:10.1038/s41467-022-34811-7

49. Kirino K, Nakahata T, Taguchi T, Saito MK. Efficient derivation of sympathetic neurons from human pluripotent stem cells with a defined condition. Sci Rep. 2018;8(1):12865. doi:10.1038/s41598-018-31256-1

50. Wu HF, Saito-Diaz K, Huang CW, et al. Parasympathetic neurons derived from human pluripotent stem cells model human diseases and development. Cell Stem Cell. 2024;31(5):734–753.e8. doi:10.1016/j.stem.2024.03.011

51. James C, Wu HF, Art J, Patel A, Zeltner N. Protocol to derive postganglionic parasympathetic neurons using human pluripotent stem cells for electrophysiological and functional assessment. STAR Protocols. 2025;6(3). doi:10.1016/j.xpro.2025.104001

52. Majd H, Samuel RM, Cesiulis A, et al. Engrafted nitrergic neurons derived from hPSCs improve gut dysmotility in mice. Nature. Published online June 25, 2025:1–10. doi:10.1038/s41586-025-09208-3

53. Achilleos A, Trainor PA. Neural crest stem cells: discovery, properties and potential for therapy. Cell Res. 2012;22(2):288–304. doi:10.1038/cr.2012.11

54. Wang WD, Melville DB, Montero-Balaguer M, Hatzopoulos AK, Knapik EW. Tfap2a and Foxd3 regulate early steps in the development of the neural crest progenitor population. Dev Biol. 2011;360(1):173–185. doi:10.1016/j.ydbio.2011.09.019

55. Wahlbuhl M, Reiprich S, Vogl MR, Bösl MR, Wegner M. Transcription factor Sox10 orchestrates activity of a neural crest-specific enhancer in the vicinity of its gene. Nucleic Acids Res. 2012;40(1):88–101. doi:10.1093/nar/gkr734

56. Liu W, Pang PD, Wu CA, Tagle D, Wu JC. New approach methodologies for drug discovery. Cell. 2026;189(7):1877–1903. doi:10.1016/j.cell.2026.02.012

57. Bradaschia-Correa V, Leclerc K, Josephson AM, et al. Hox gene expression determines cell fate of adult periosteal stem/progenitor cells. Sci Rep. 2019;9:5043. doi:10.1038/s41598-019-41639-7

