## Supplemental Figures for "Optimized method for deriving regionally discrete neuromesodermal progenitors with trilineage potential from human pluripotent stem cells": Supplemental Figures and Text.pdf

### Supplemental Figure 1

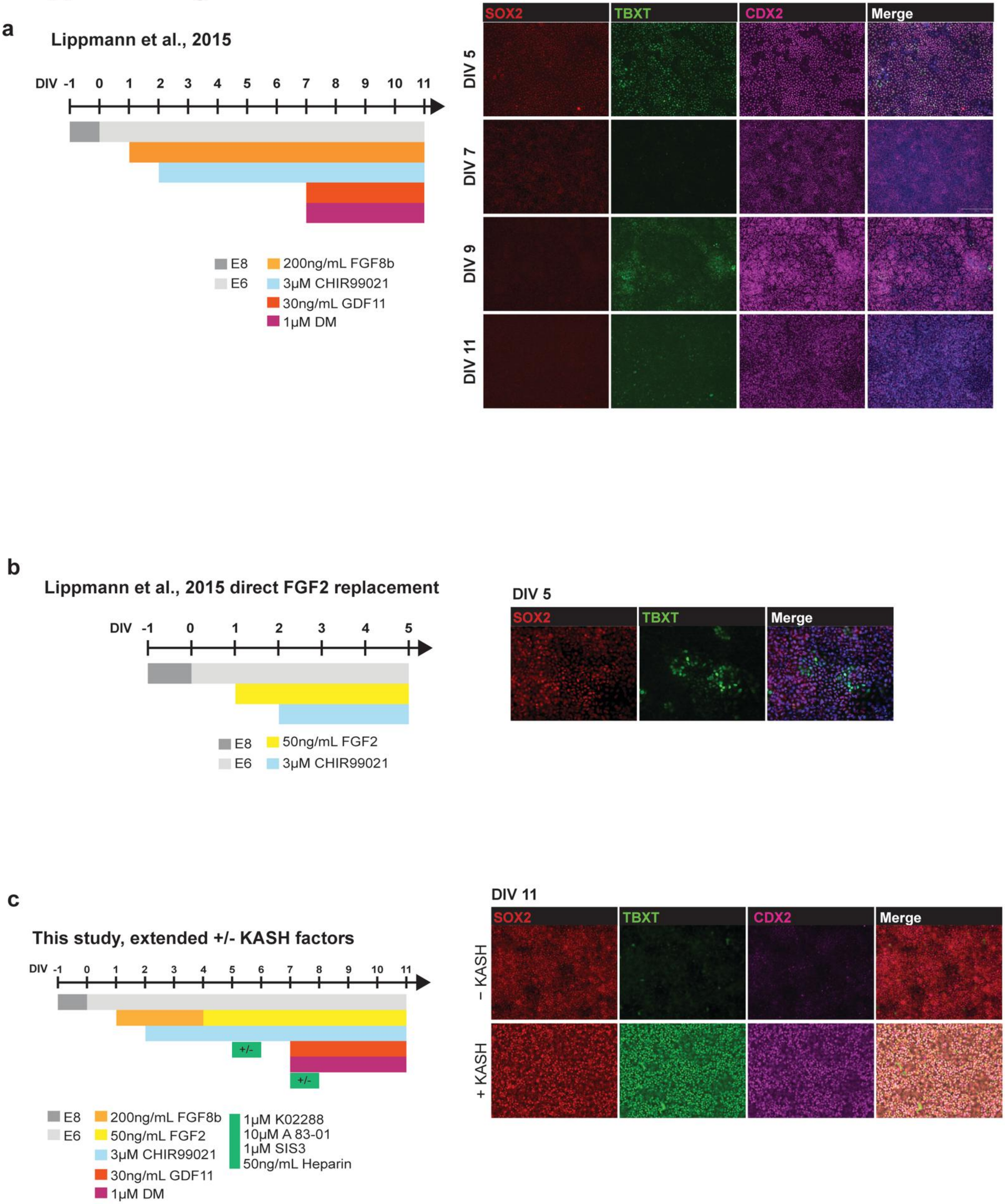

**Fig S1 – Alternative NMP differentiation protocols do not sustain NMP identity.**

(A) Lippmann et al., 2015 protocol to generate NMPs at 4 defined RC identities. ICC for SOX2 (red), TBXT (green), CDX2 (magenta)

(B) Lippmann et al., 2015 directly replacing FGF8b for FGF2 from DIV 1 to 6. ICC for SOX2 (red), TBXT (green).

(C) KASH NMP differentiation (this study) extended to DIV 11 with or without addition of KASH factors at two passaging timepoints. ICC for SOX2 (red), TBXT (green), CDX2 (magenta)

### Supplemental Figure 2

**a**

#### IMR90-D hiPSC

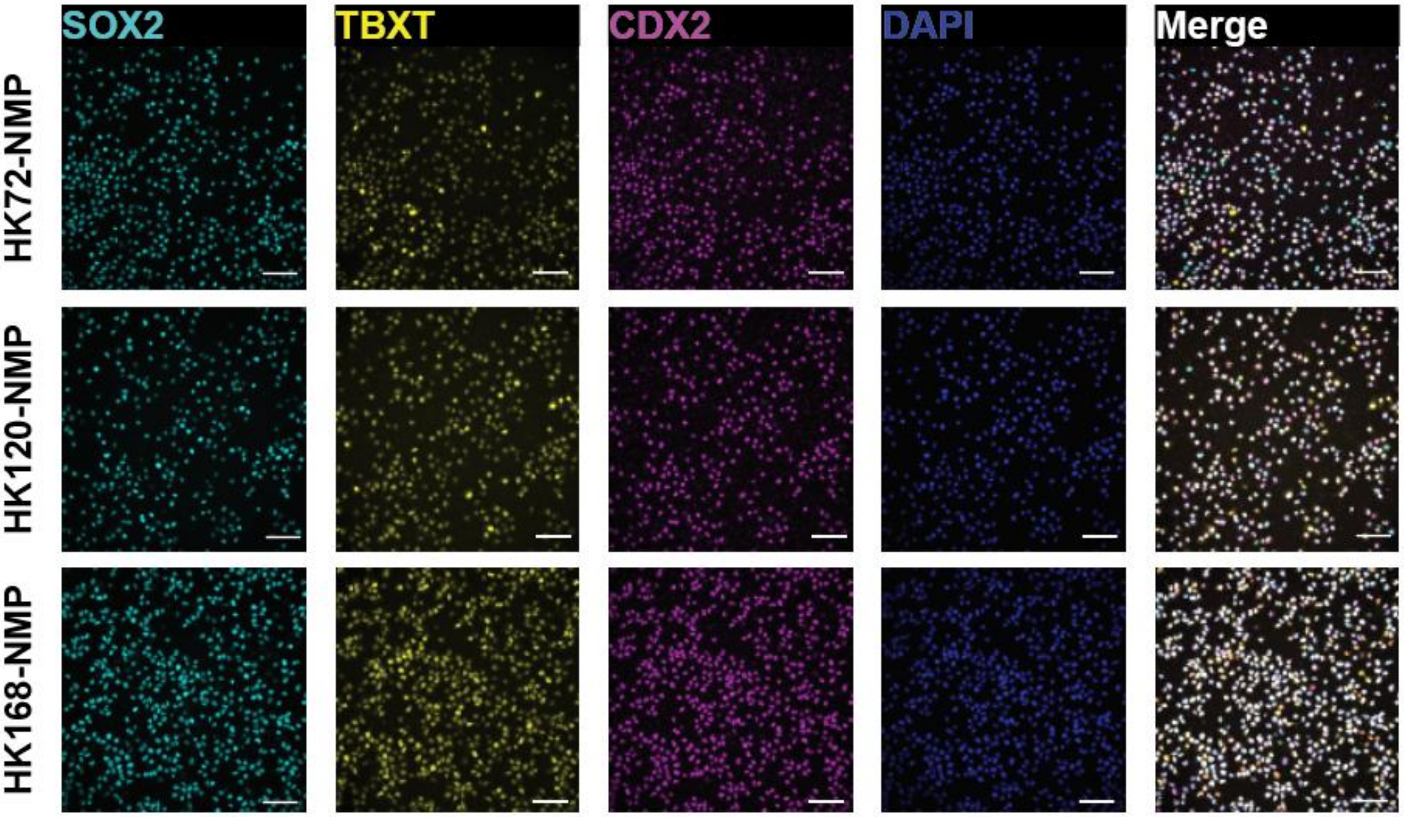


**b**

#### KOLF 2.1J hiPSC

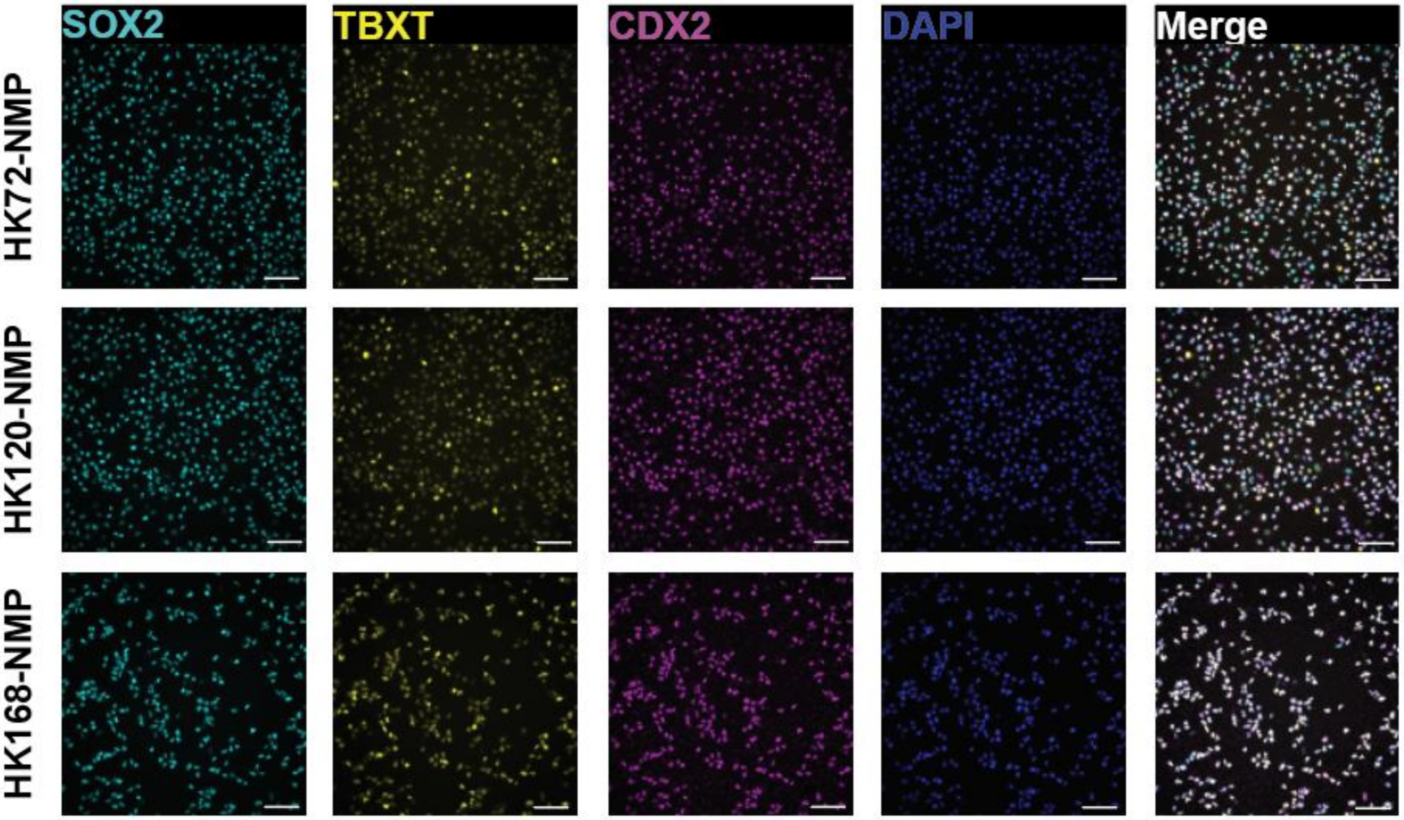

**Fig S2 – KASH protocol can sustain NMP identity in hiPSC cell lines**

(A) HK72-, HK120-, and HK168-NMPs from IMR90-D hiPSC cell line

(B) HK72-, HK120-, and HK168-NMPs from KOLF2.1J hiPSC cell line

### Supplemental Figure 3

**a**

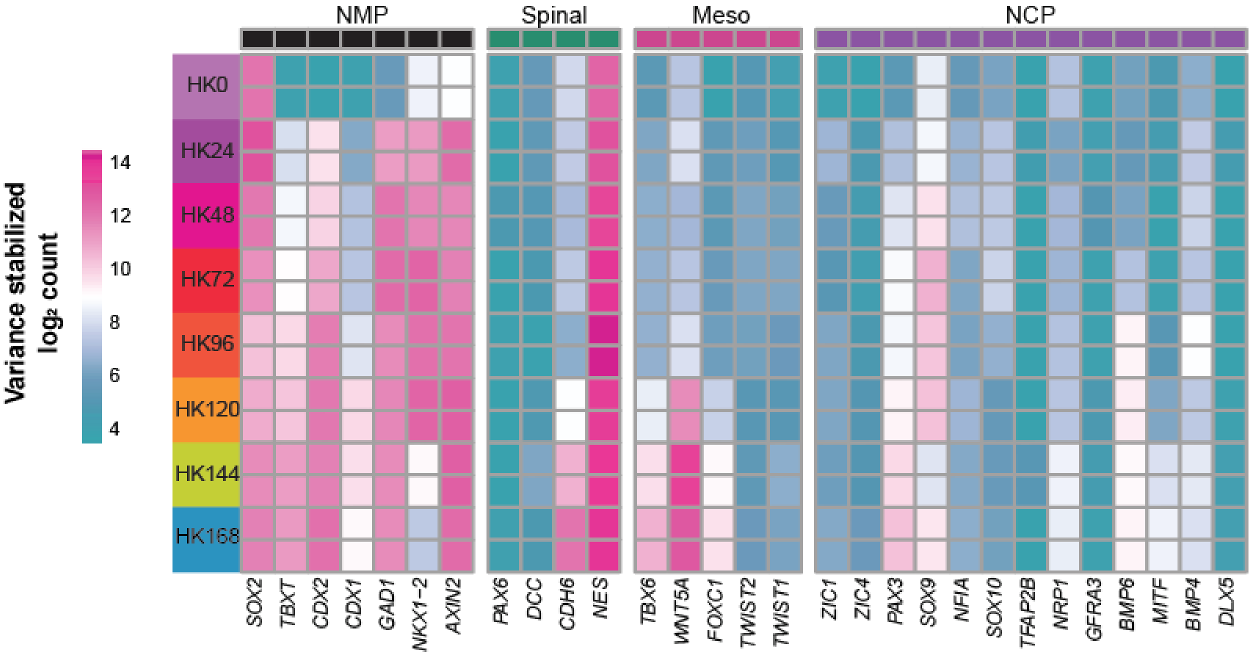



**Fig S3 – Key NMP markers assessed by RNA-seq compared to spinal, mesodermal, and neural crest markers.**
(A) Variance stabilized $log_2$ counts for NMP populations at 24hr timepoints.

### Supplemental Figure 4

**a**

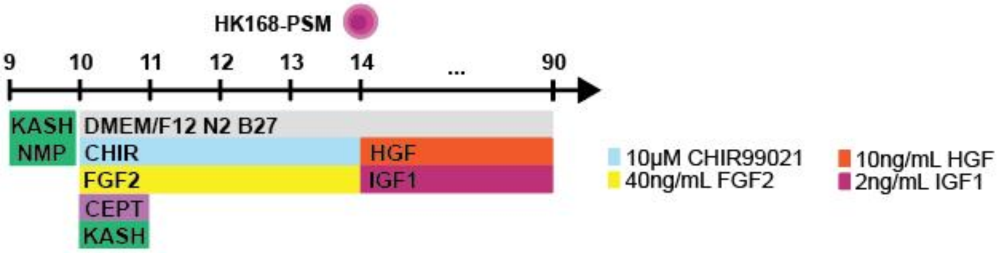


**b**

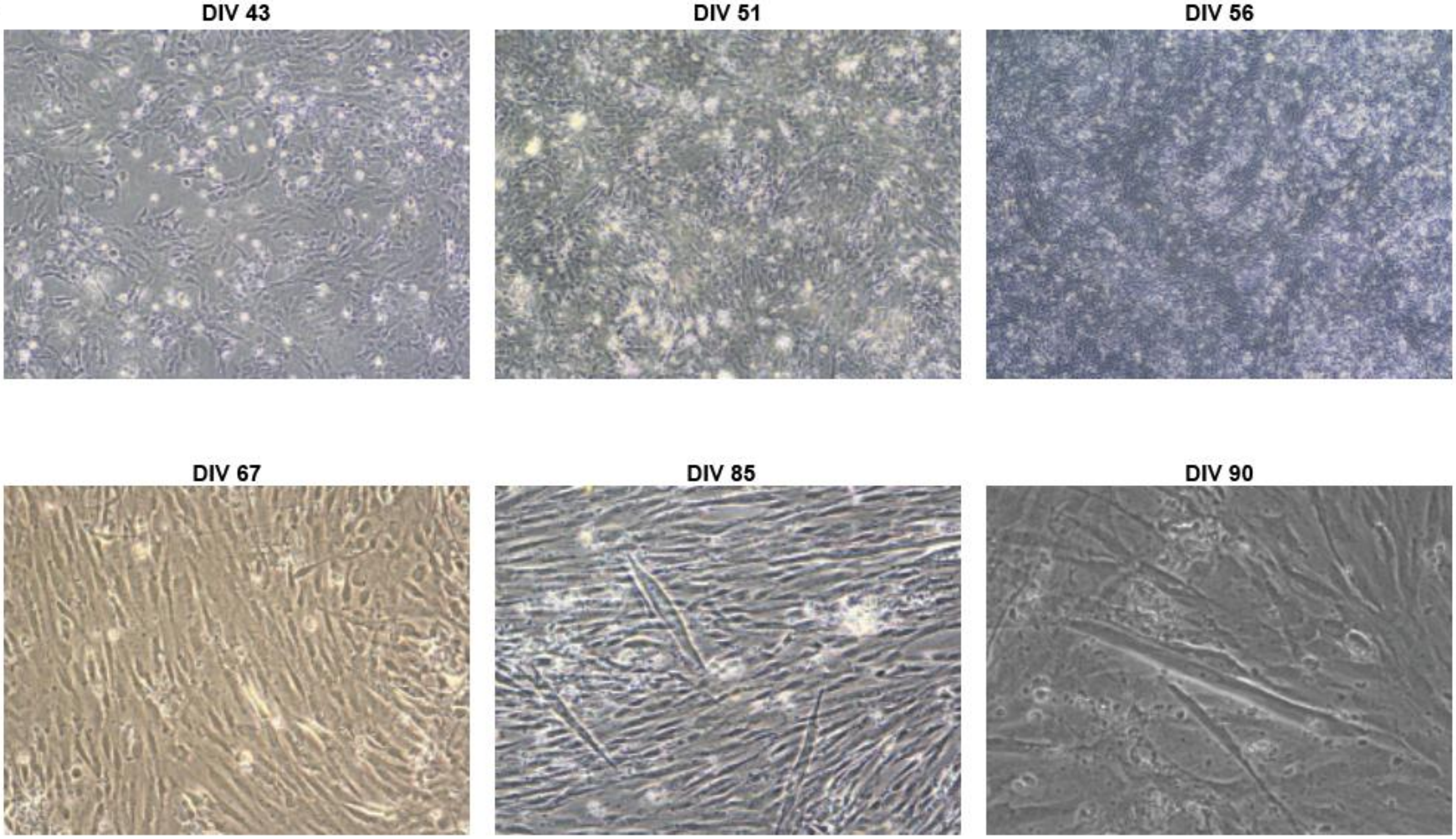


**Fig S4 – PSM Maturation to skeletal muscle**

(A) Differentiation schematic from HK168-PSM to skeletal muscle in 90 days
(B) Representative brightfield images throughout maturation protocol
